# Introducing an R package for time-ordered network analysis: *ecoTemporalNet*

**DOI:** 10.64898/2026.12.10.773044

**Authors:** Aji John, Volker H W Rudolf, Janneke Hille Ris Lambers

## Abstract

Climate change is altering the timing of biological activity, often reshaping temporal overlap among co-occurring species. However, tools for quantifying how these shifts reorganize ecological communities remain limited. Here, we introduce the R package *ecoTemporalNet*, which applies a time-ordered network framework to phenological data to quantify the temporal structure of ecological communities. The package enables the construction of directed temporal co-occurrence networks and the computation of metrics describing connectivity, persistence, and temporal variability. By explicitly quantifying overlap among species, *ecoTemporalNet* captures community organization beyond traditional summaries based solely on mean timing or duration. We demonstrate the usage of *ecoTemporalNet* from data preparation to calculating and interpreting these network metrics. We also present a basic case study to illustrate the use of this package by comparing temporal network metrics of wildflower communities across years and elevation. By explicitly quantifying temporal overlap and connectivity, *ecoTemporalNet* reveals emergent and temporally dynamic structure in ecological communities that is not typically captured by species-level phenological metrics alone. Because many ecological processes are structured by temporal overlap of groups of species, this framework is broadly applicable across systems including migration, host–parasite dynamics, and succession, providing a flexible approach for understanding how temporal structure shapes ecological communities under environmental change.

## Introduction

The structure and composition of communities has long been of interest to ecologists, as an outcome of deterministic and stochastic forces that influence which species arrive at specific locations, survive and persist, and have their abundances modified in turn by their interactions with other species (Chase 2003, Vellend 2010, HilleRisLambers et al. 2012). Global change has even further increased interest in community assembly, as land use change, climate change, pollution and the loss and gain of species cause communities to disassemble and reassemble in response to the abiotic and biotic changes these global change factors bring (Hautier et al. 2009, Cannone and Pignatti 2014, Harpole et al. 2017, Fadrique et al. 2018). However, despite the many studies demonstrating that community composition is highly dynamic temporally, most ecologists consider snapshot or averaged communities, while ignoring the seasonal (or long-term) variation in when species are active (i.e. their phenology). Because differences in phenology can determine whether or not co-occurring species interact (e.g. plants and pollinators or predator and prey), and those interactions have consequences for a wide variety of community and ecosystem level processes (e.g. coexistence, energy and nutrient flow), it is critical we have metrics to describe the temporal structure of communities when their corresponding members vary in the timing of their activities.

We argue that temporal organization is a fundamental, yet often understudied dimension of ecological communities (Yin and Rudolf 2024). Many studies on phenology at the community level acknowledge this, but most focus on average patterns among community members for generalization (Theobald et al. 2017), pair-wise co-flowering (CaraDonna et al. 2014), or ordination-based dissimilarity metrics (Buckley et al. 2021). These studies have led to important insights but can miss others because time operates in a fundamentally different way than space does due to its directionality. This means that the order in which species are active, their overlapping activity patterns, and how these are distributed over time influences the entire interaction network, something that is difficult to capture with most approaches. As climate change increasingly alters the relative phenological timing of co-occurring species, we believe that understanding how communities are structured in time and how that structure shifts is critical for predicting ecological responses (CaraDonna et al. 2014, Parmesan and Hanley 2015, Rudolf 2019, Yin and Rudolf 2024).

Time-ordered networks are a powerful framework for capturing temporal dependencies and directional influence among species that has only recently been introduced to the ecological community (Yin and Rudolf 2024). This analytical approach is compelling, because it provides metrics to describe whole-community metrics (e.g. average duration of activity, average number of partners based on shared activity), pairwise metrics akin to interaction-level metrics (e.g. duration of specific overlaps), interval based metrics (e.g. whether activity is clustered in time or randomly distributed), and species-level metrics (e.g. number of species active before or after a focal species - potentially relevant to priority effects) (Fig. 1). This allows one to put the temporal patterns of individual species in a larger community context and quantify and compare the temporal organization of entire communities. Unfortunately, time-ordered networks have been somewhat underutilized in ecology, which we believe is partly due to the absence of accessible, end-to-end tools for constructing and analyzing temporal ecological networks from field-based phenology data.

**Figure 1.**
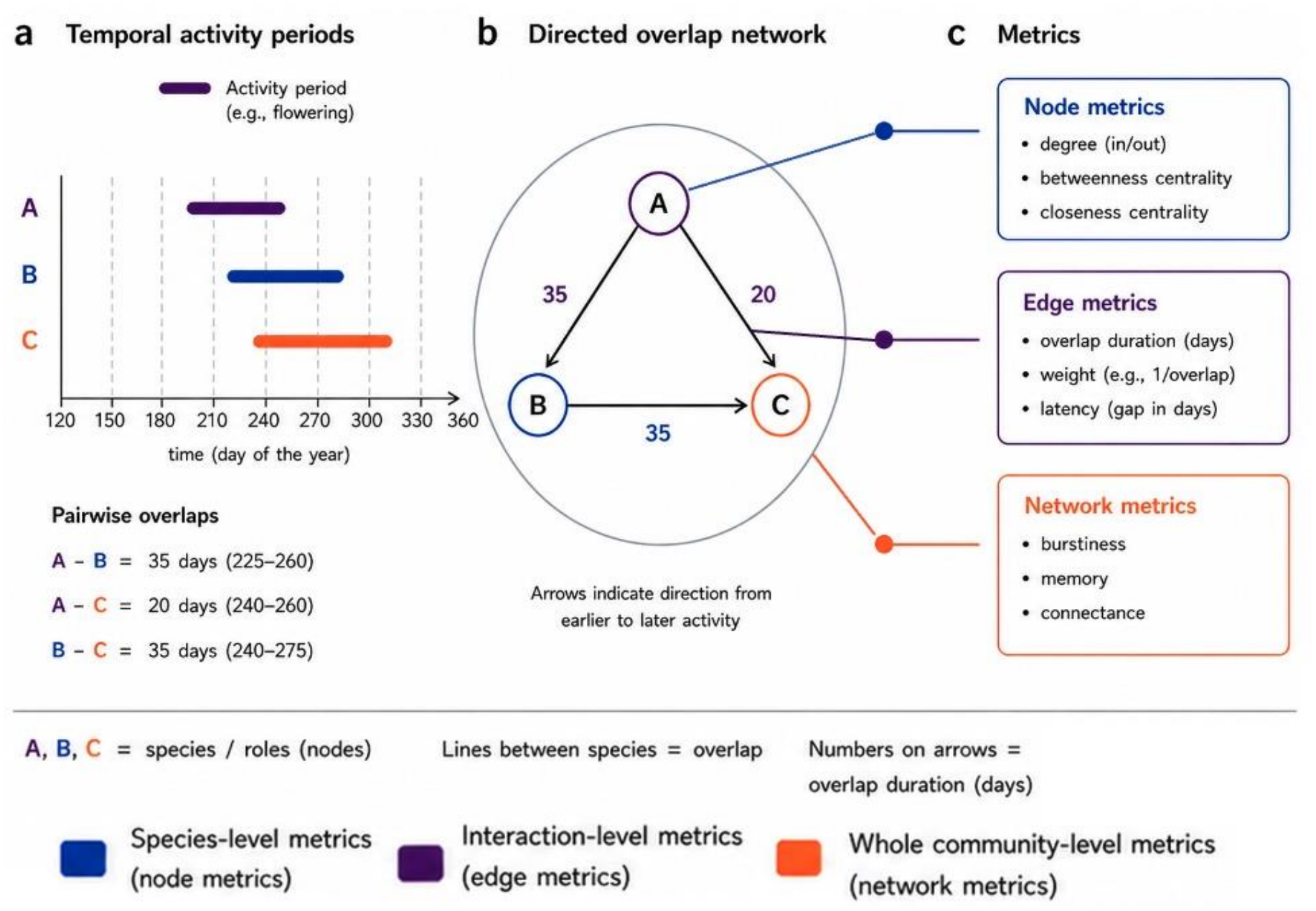
From temporal overlap to network structure and metrics. (a) Species activity periods (e.g., flowering phenology) across the day of year illustrate temporal overlap among taxa. Overlapping intervals define pairwise associations (A–>B, A–>C, B–>C), with overlap duration quantified in days. (b) These overlaps are translated into a directed acyclic network, where nodes represent species and edges represent temporal overlap, with direction reflecting progression from earlier to later activity. Edge weights correspond to overlap duration. (c) Network structure enables quantification of a range of metrics across multiple levels of organization: edge-level metrics (e.g. overlap duration, derived weights, latency), node-level metrics (e.g. degree, betweenness, closeness), and whole-network properties (e.g. burstiness, memory, edge density (connectance)).

To address this gap, we introduce *ecoTemporalNet*, an R package that implements a suite of temporal network metrics (see Table 1) in a reproducible and user-friendly workflow while relying on widely used approaches in contemporary phenology and community ecology (Yin and Rudolf 2024). Unlike existing general-purpose network packages (e.g., *tsna*, *networkDynamic*, *igraph*), *ecoTemporalNet* is tailored to ecological time-series data, with built-in support for calculating many phenology-specific metrics (Table 1). It also includes built-in support for comparing these metrics across spatial or experimental groups (e.g., elevation bands, years), and user-friendly tools to construct time-ordered co-occurrence networks. Our focus on directional influence using time-respecting paths also distinguishes it from static approaches, making it particularly relevant for users interested in ecological forecasting and community phenology.

**Table 1.**
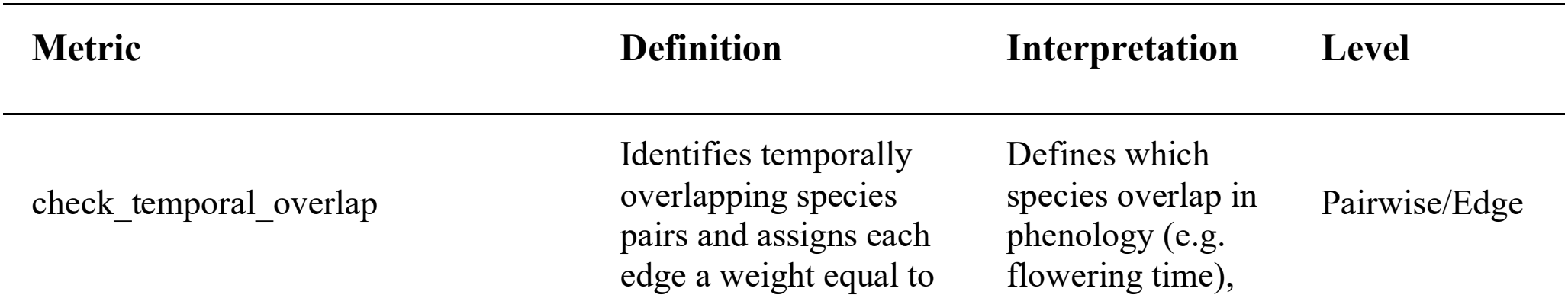
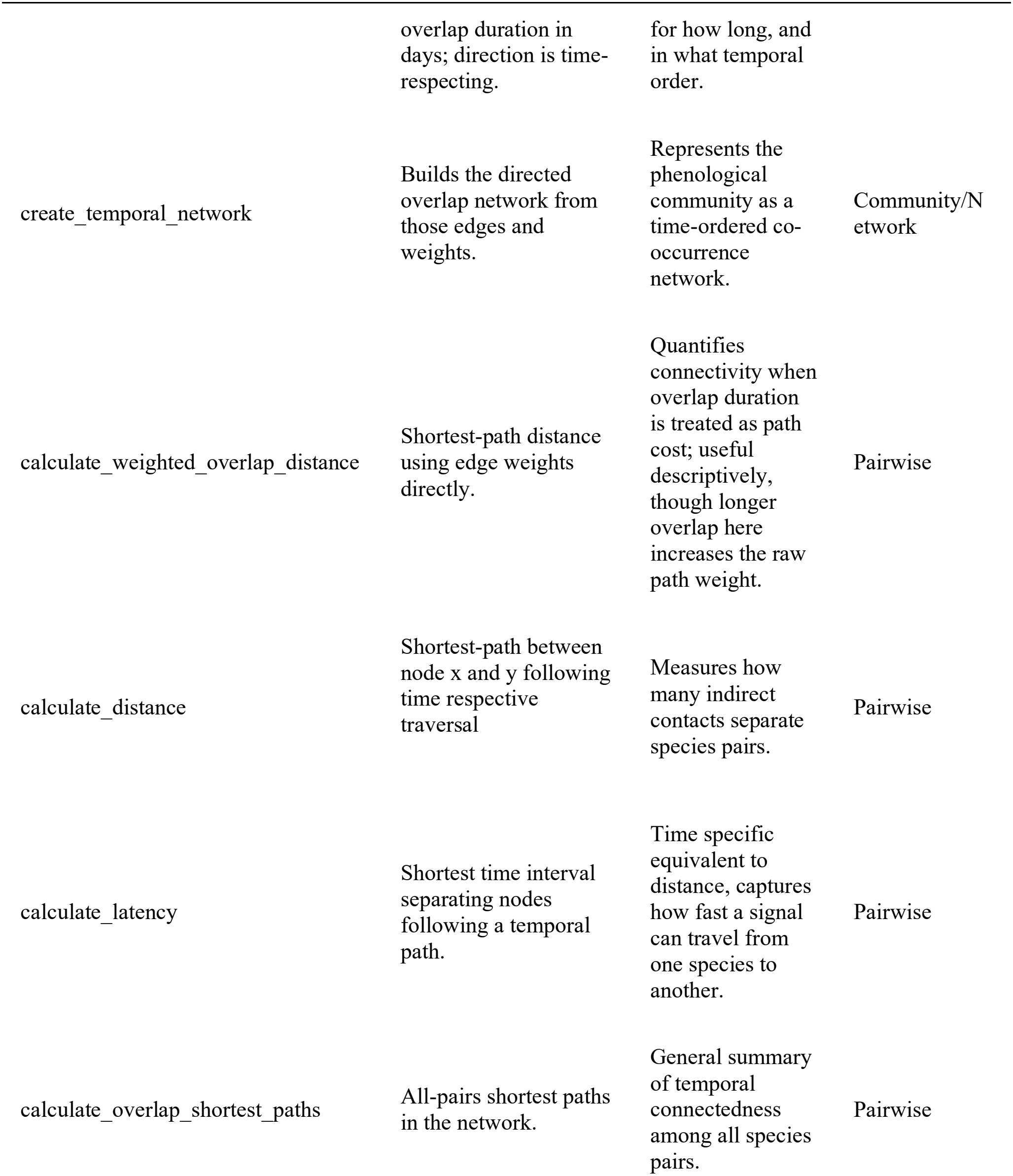
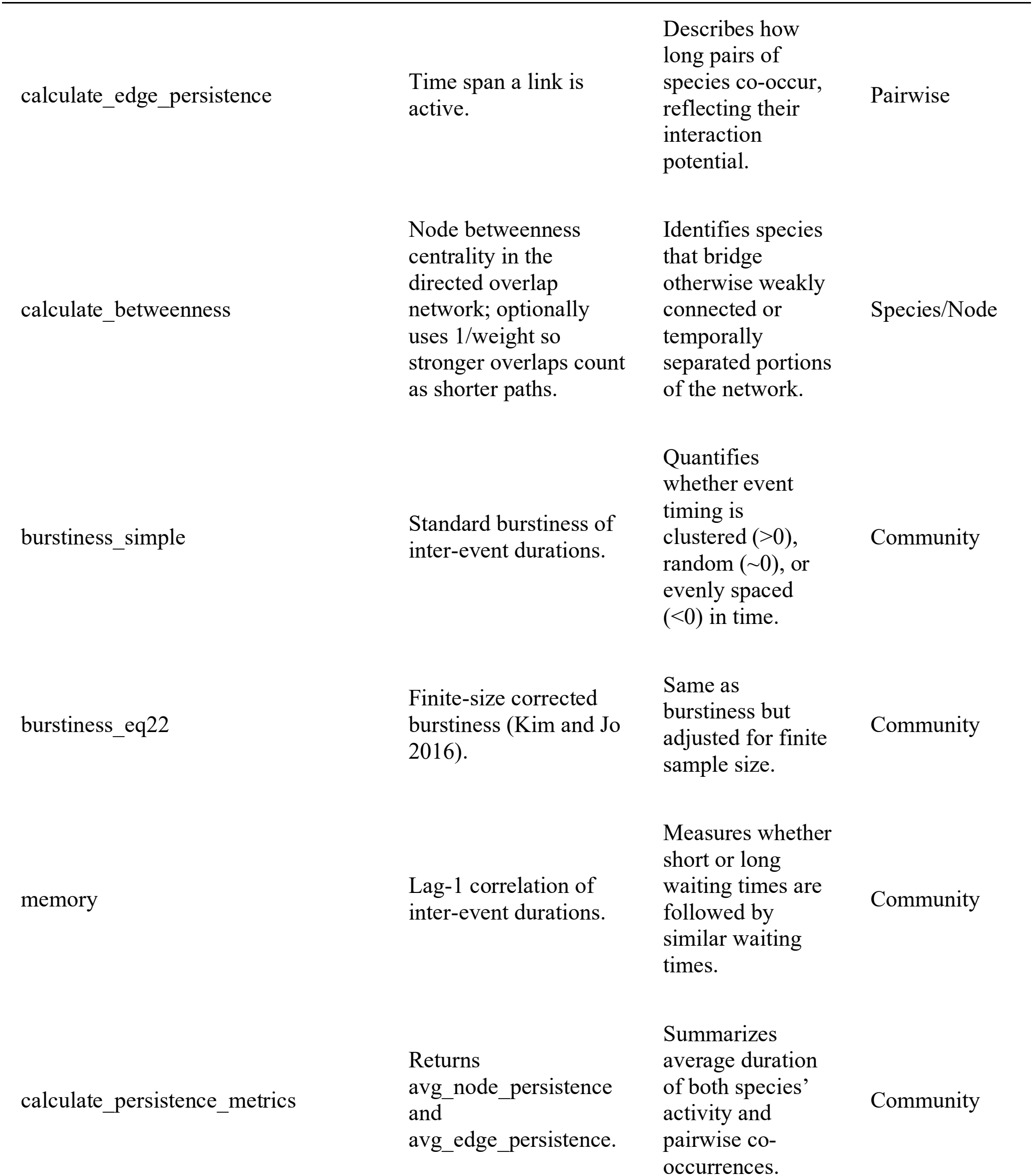
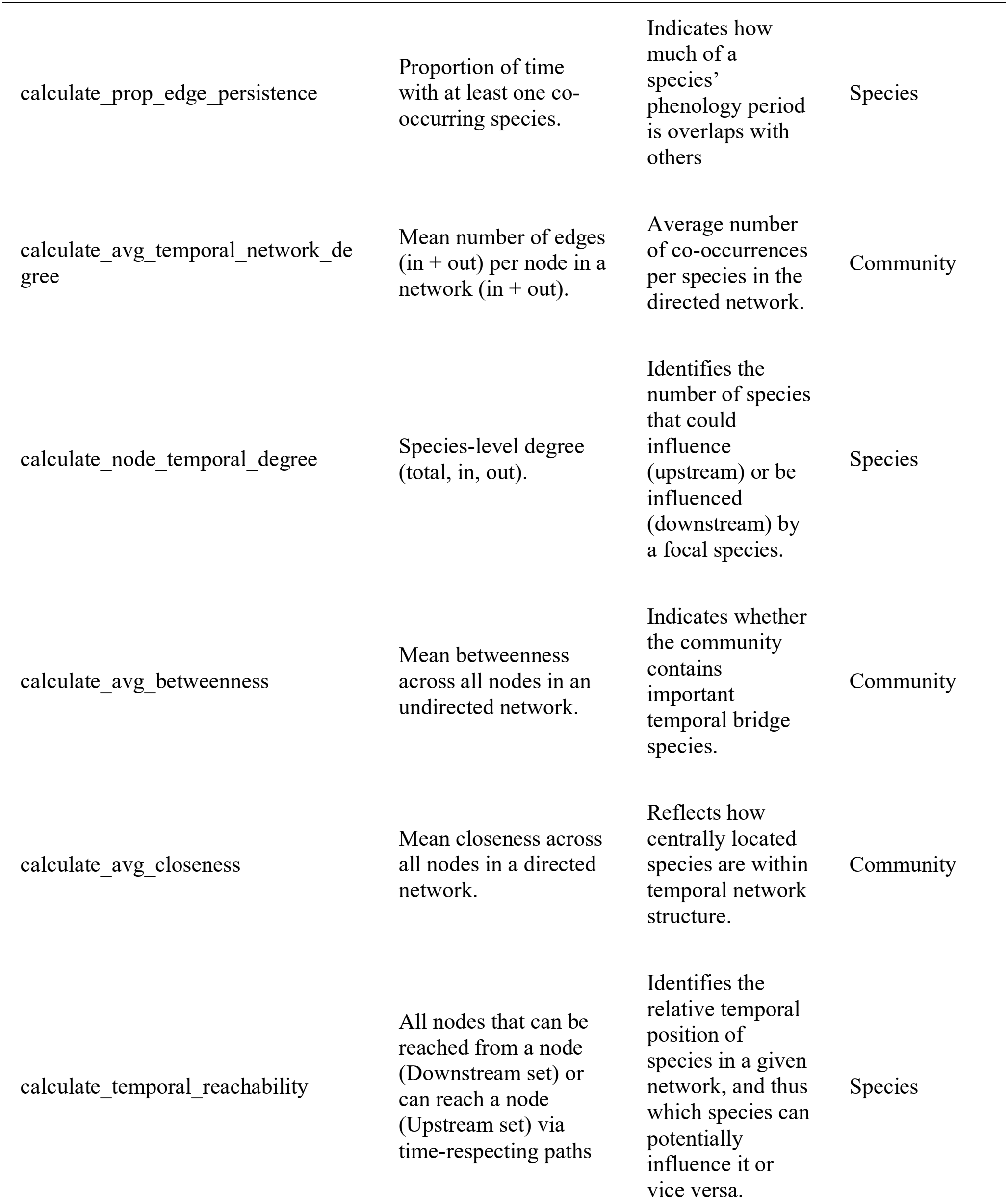
Key functions of the *ecoTemporalNet* package.

| **Metric** | **Definition** | **Interpretation** | **Level** |
|---|---|---|---|
| check_temporal_overlap | Identifies temporally overlapping species pairs and assigns each edge a weight equal to overlap duration in days; direction is time-respecting. | Defines which species overlap in phenology (e.g. flowering time), for how long, and in what temporal order. | Pairwise/Edge |
| create_temporal_network | Builds the directed overlap network from those edges and weights. | Represents the phenological community as a time-ordered co-occurrence network. | Community/Network |
| calculate_weighted_overlap_distance | Shortest-path distance using edge weights directly. | Quantifies connectivity when overlap duration is treated as path cost; useful descriptively, though longer overlap here increases the raw path weight. | Pairwise |
| calculate_distance | Shortest-path between node x and y following time respective traversal | Measures how many indirect contacts separate species pairs. | Pairwise |
| calculate_latency | Shortest time interval separating nodes following a temporal path. | Time specific equivalent to distance, captures how fast a signal can travel from one species to another. | Pairwise |
| calculate_overlap_shortest_paths | All-pairs shortest paths in the network. | General summary of temporal connectedness among all species pairs. | Pairwise |
| calculate_edge_persistence | Time span a link is active. | Describes how long pairs of species co-occur, reflecting their interaction potential. | Pairwise |
| calculate_betweenness | Node betweenness centrality in the directed overlap network; optionally uses 1/weight so stronger overlaps count as shorter paths. | Identifies species that bridge otherwise weakly connected or temporally separated portions of the network. | Species/Node |
| burstiness_simple | Standard burstiness of inter-event durations. | Quantifies whether event timing is clustered (>0), random (~0), or evenly spaced (<0) in time. | Community |
| burstiness_eq22 | Finite-size corrected burstiness (Kim and Jo 2016). | Same as burstiness but adjusted for finite sample size. | Community |
| memory | Lag-1 correlation of inter-event durations. | Measures whether short or long waiting times are followed by similar waiting times. | Community |
| calculate_persistence_metrics | Returns avg_node_persistence and avg_edge_persistence. | Summarizes average duration of both species’ activity and pairwise co-occurrences. | Community |
| calculate_prop_edge_persistence | Proportion of time with at least one co-occurring species. | Indicates how much of a species’ phenology period is overlaps with others | Species |
| calculate_avg_temporal_network_degree | Mean number of edges (in + out) per node in a network (in + out). | Average number of co-occurrences per species in the directed network. | Community |
| calculate_node_temporal_degree | Species-level degree (total, in, out). | Identifies the number of species that could influence (upstream) or be influenced (downstream) by a focal species. | Species |
| calculate_avg_betweenness | Mean betweenness across all nodes in an undirected network. | Indicates whether the community contains important temporal bridge species. | Community |
| calculate_avg_closeness | Mean closeness across all nodes in a directed network. | Reflects how centrally located species are within temporal network structure. | Community |
| calculate_temporal_reachability | All nodes that can be reached from a node (Downstream set) or can reach a node (Upstream set) via time-respecting paths | Identifies the relative temporal position of species in a given network, and thus which species can potentially influence it or vice versa. | Species |

A defining feature of *ecoTemporalNet* is its ability to generate reproducible and scalable outputs across large phenological datasets—supporting both observational and experimental workflows. It integrates survey to network analysis by automating key steps such as overlap detection, network construction, and metric computation; the package reduces the barrier to applying temporal network theory in ecology. This helps to open access to advanced analytics for a broader range of ecologists working on problems with a temporal aspect - including those focused on specific interactions that develop within a season (e.g. the development of plant-pollinator networks), studies of long-term responses to interventions or disturbances (e.g. recovery from hurricanes or community assembly following restoration), or the identification of which species within interaction networks are most likely to influence or be influenced by climate-change induced extinctions. These are just a few examples of the types of temporal community questions that can be addressed with this approach.

## R package ecoTemporalNet

The *ecoTemporalNet* package provides a complete toolkit for constructing and analyzing time-ordered phenological networks (Yin and Rudolf 2024), offering a framework for quantifying temporal dynamics in communities whose interactions between members depend on timing (phenology). The framework is broadly applicable across ecological systems, where temporal overlap influences the potential of interaction. Specifically, the package integrates (a) the generation of temporal co-occurrence networks from species-specific phenology time series data, (b) computation of node and network-level metrics, and (c) visualization and export of influence dynamics across elevation bands/ treatments.

### Time-ordered networks

*ecoTemporalNet* constructs time-ordered ecological networks by defining species (or other biological entities) as nodes and their overlapping activity periods as edges. Generally, two nodes are considered connected if their temporal intervals intersect, i.e., min (end₁, end₂) ≥ max (start₁, start₂), but can also be alternatively determined by the user. Edges can optionally be weighted by the number of overlapping days to reflect interaction intensity or co-occurrence strength. Users may also define alternative edge weights tailored to their ecological process of interest (e.g., abundance-weighted overlap, resource use similarity where connections depend on shared resources). Networks are directed by default, with edges pointing from earlier to later onset; onsets that are equal are ordered by earlier end date followed by species name.

### Metrics

*ecoTemporalNet* computes a suite of temporal network metrics (including those proposed by Ying & Rudolf 2024) that can be applied to spatial or temporal groupings (e.g., by year, site, elevation or a combination thereof). Below we describe each metric, its ecological interpretation and the grouping (Table 1).

### Using ecoTemporalNet

To illustrate a sample usage, we use phenology observations from a previous study that spanned five years (2011–2015) across a 411-m elevational gradient (1490–1901 m) in subalpine and alpine meadows of Mount Rainier National Park (MORA) located in Washington State (Theobald et al. 2017). At minimum, *ecoTemporalNet* requires an activity interval for each species, to infer the first and last day on which each species was observed flowering (Table 2). Support for survey observations are also provided but species-date combinations must be unique within each site/year.

**Table 2.** *ecoTemporalNet* required column headers for species intervals and survey observations.

| **Input format** | **Columns** | **Description** |
|---|---|---|
| Species intervals | species, start_day, end_day | One continuous interval per species. Days (day of the year) must be finite integers; both endpoints are included. |
| Calendar-date intervals | species, start_date, end_date | Alternative interval format using R Date values or YYYY-MM-DD strings within one calendar year. |
| Survey observations | species, date, presence | One record per species and survey date. Presence is 1/TRUE, observed absence is 0/FALSE, and unknown status is NA. |
| Optional survey grouping | site, year | Separate networks by site and year. Site defaults to "community"; year is derived from dates and checked if supplied. |

Below code shows how one could prepare one such dataset; we assume that there is a single start and end date per species.

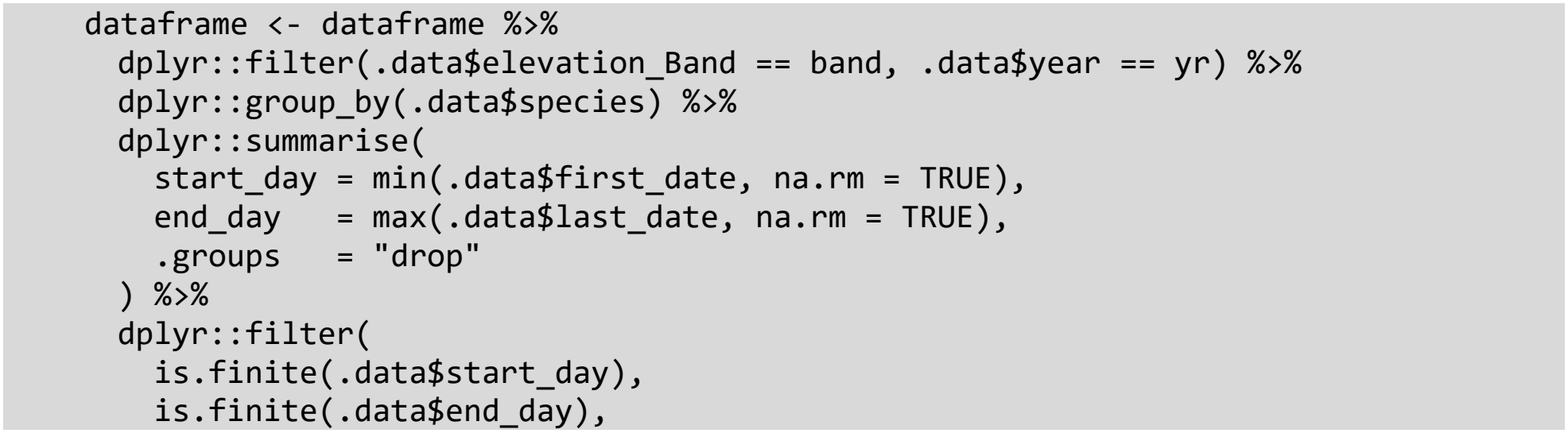
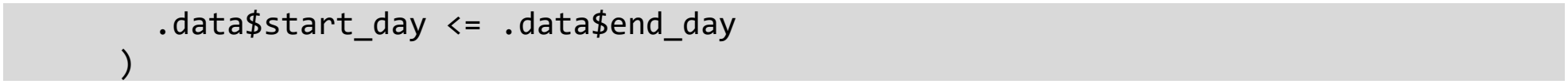

Once dataset is prepared, we create a temporal network where species are the nodes, and the edges signify overlap between their flowering periods; the code below assume that we have it filtered by one year.

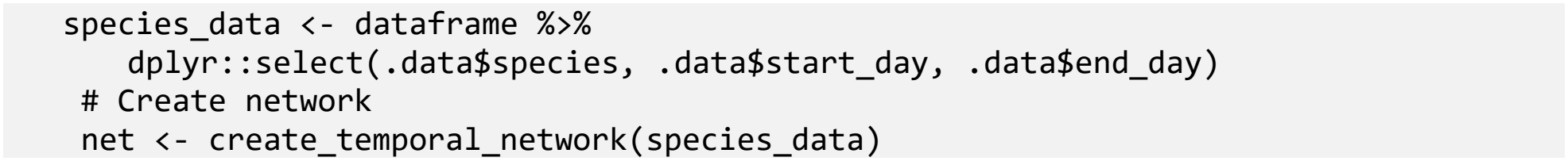

Below code shows how to invoke some of the available functions; they translate to metrics *burstiness*, *edge persistence* and *betweenness*. Other metrics are described in Table 1; note that some of them are directly calculated using species dataset whereas others are calculated from the constructed temporal network.

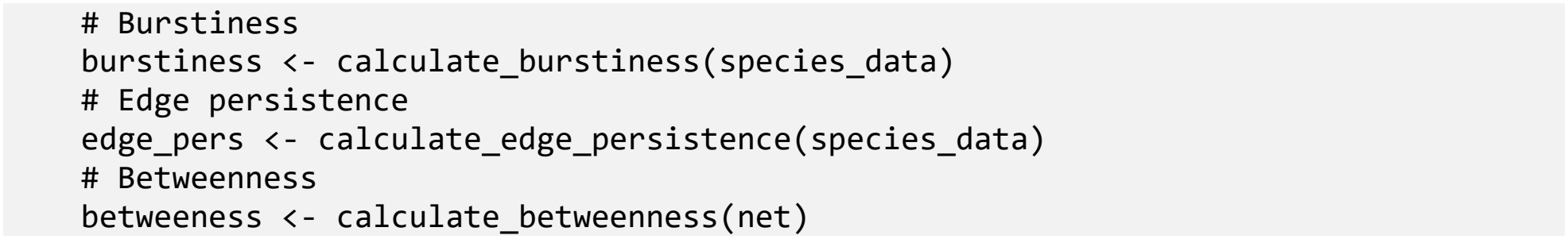

For using community survey data, *ecoTemporalNet* provides an adapter where users can feed the dated observations directly through *prepare_phenology().* Here, each record needs to indicate species, survey date, and presence indicator for the interested phenological stage. The adapter function constructs onset-directed network by default, does all the data wrangling and provides species and community level summaries.

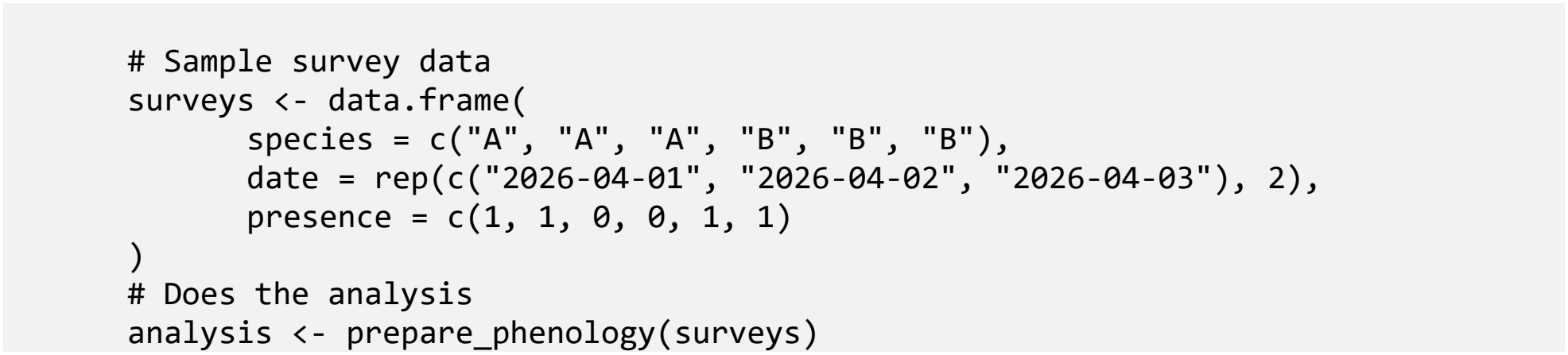
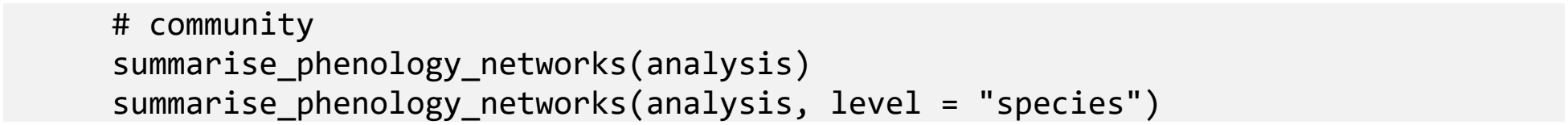

### Case study – comparing patterns across years and elevations

To characterize changes in temporal interaction structure using *ecoTemporalNet*, we use the same dataset in the example above to compare the temporal network metrics across years and elevations. These metrics demonstrate that co-flowering networks were highly connected across all elevation bands, with nearly all networks forming a single connected component across years (Fig. 2). Network size and connectivity varied across elevations, with mid-elevation communities consistently exhibiting the highest number of edges and mean degree, followed by low-elevation communities, while high-elevation networks were less connected overall. Mean overlap duration was also greatest at mid elevations. Betweenness centrality was uniformly low across all networks. Closeness values were generally higher in smaller, high-elevation networks and lower in larger mid- and low-elevation networks, reflecting differences in network size and reachability. Overlap-based burstiness was consistently low and negative across all elevations.

**Figure 2.**
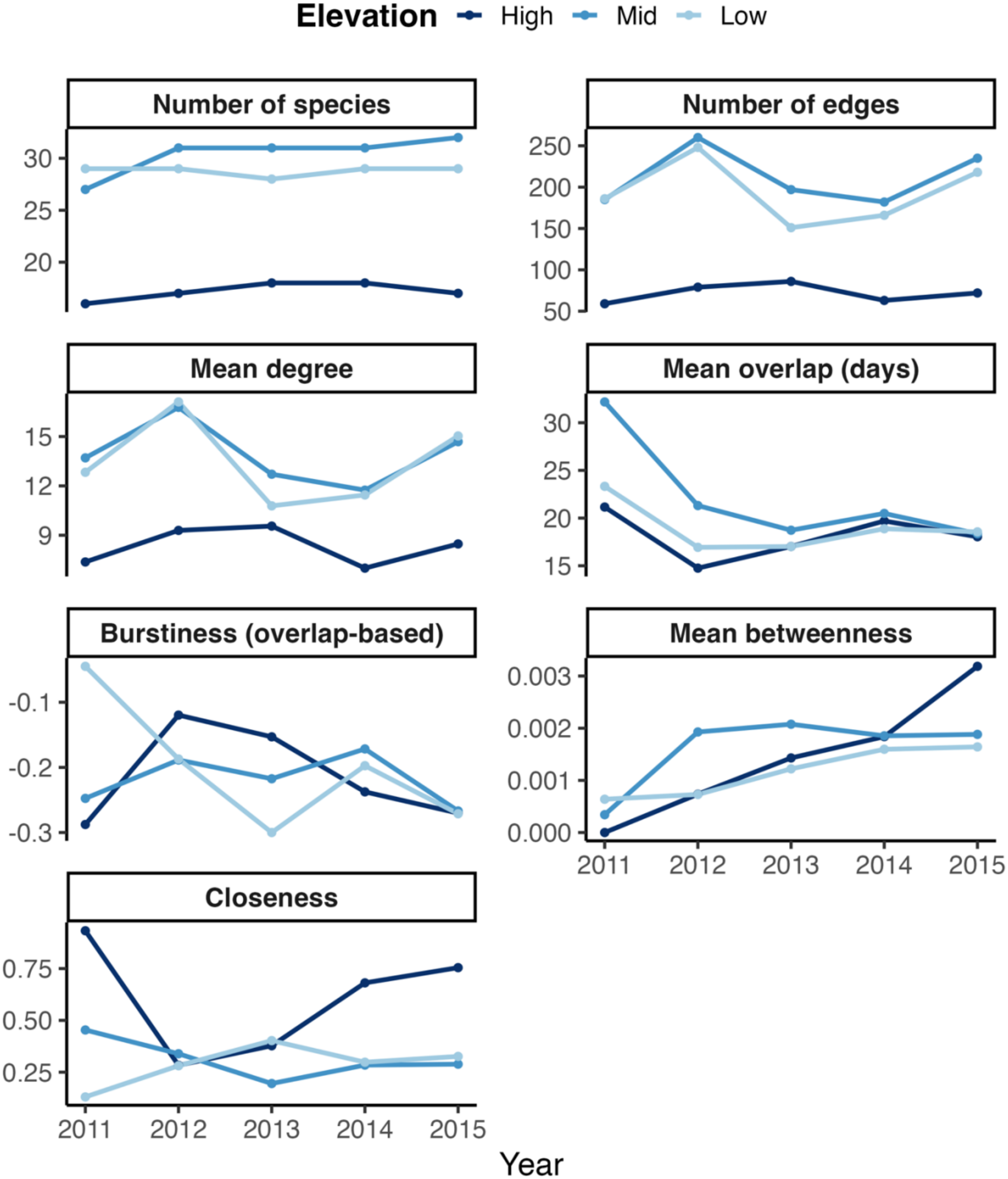
Temporal dynamics of flowering networks across elevation bands (Low, Mid, High). Panels show species richness (number of species), network size (number of edges), mean degree, mean betweenness centrality, mean overlap duration (days), and overlap-based burstiness. Species richness and network size generally increased or remained stable over time, particularly at mid elevations. Mean degree and overlap duration peaked in earlier years (e.g., 2012–2013) and were lower in later years, especially at high elevations. Overlap-based burstiness captures heterogeneity in pairwise flowering overlap durations, reflecting variation in the temporal structure of species interactions.

These metrics contribute nuance and a whole community perspective that was not evident from earlier studies using more traditional approaches. Specifically, these metrics demonstrate substantial elevational variation in flowering community structure, and large annual fluctuations in network structure despite similar species richness (Fig 2). In the climatically extreme year of 2015 (Fig. 3), where previous studies demonstrate that flowering occurred a full month earlier (Theobald et al. 2017), we found less overlap among species and lower betweenness (less bridging). In all, these temporal and elevational differences in network structure are likely to strongly influence plant-pollinator interactions and require quantification of the temporal network metrics we showcase here.

**Figure 3.**
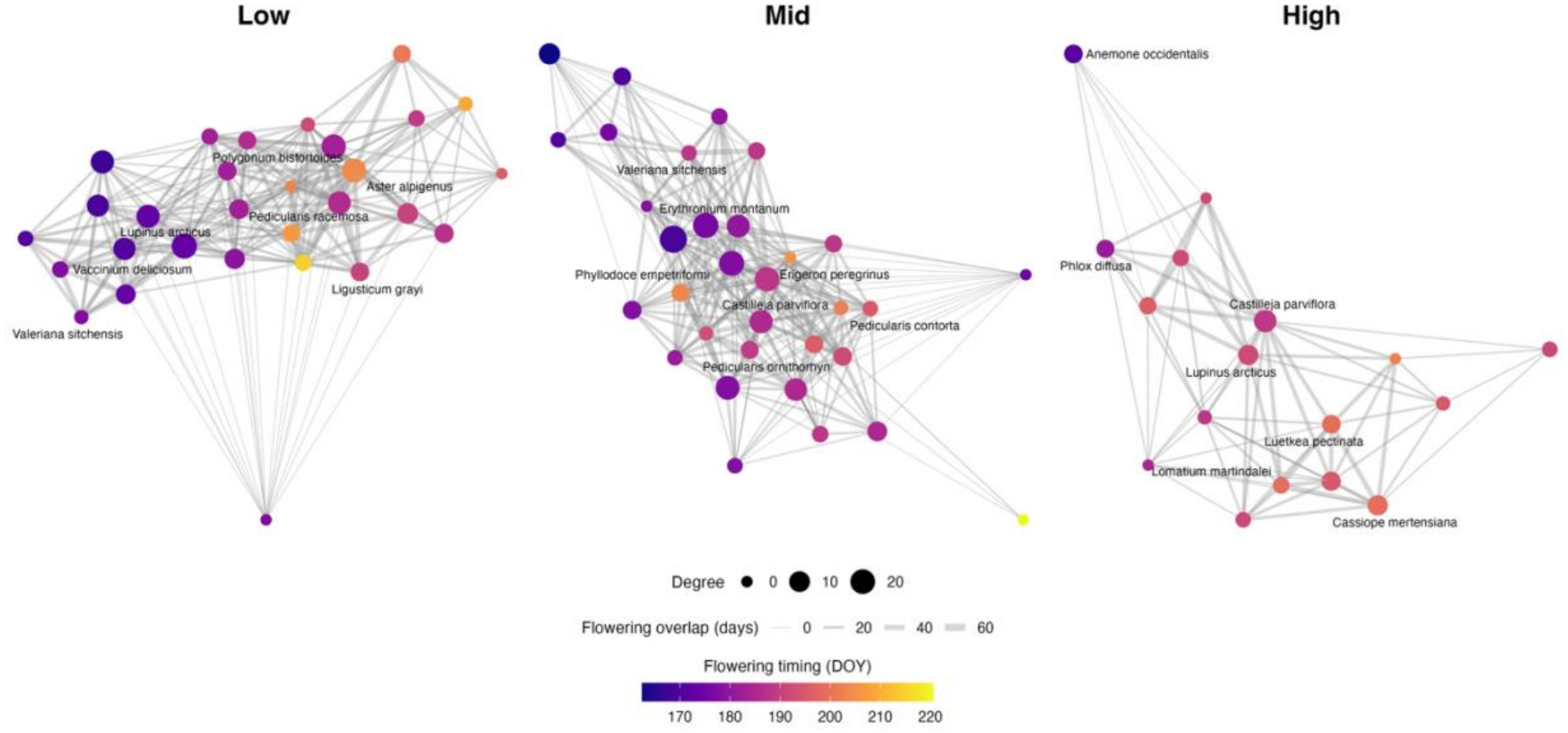
Co-flowering networks in climatic extreme year of 2015 across elevations (Low, Mid, High). Nodes here are species where the size is proportional to number of co-flowering partners, and the colors represents mean flowering day of year. Edges signify species that overlap in their flowering periods, and the edge width is proportional to duration of flowering overlap in days. Note that not all species are named.

## Discussion

As climate change continues to alter the timing, duration, and synchrony of biological activity, tools that explicitly capture temporal structure will become increasingly important. The *ecoTemporalNet* package presented here allows researchers to quantify, analyze, and visualize the temporal architecture of ecological communities, providing a flexible and powerful framework for studying the fundamental processes that shape natural communities and how they respond to environmental change across spatial and temporal gradients (Yin and Rudolf 2024).

### Implications for temporal community reassembly

Because many ecological interactions depend on temporal overlap, even subtle shifts in phenology can have disproportionate effects on community dynamics. In this context, temporal network metrics offer a way to move beyond species-level responses and toward a more integrated understanding of community reorganization under environmental change (Yin and Rudolf 2024). While the case study presented here focus on alpine plant communities, the *ecoTemporalNet* framework is broadly applicable to a wide range of ecological systems in which temporal overlap governs interaction potential. Any system characterized by time-bounded activity windows, such as breeding periods, migration timing, resource availability, or recovery following disturbance regimes can be represented using time-ordered networks (Yin and Rudolf 2024).

For example, temporal networks could be used to examine migration overlap among bird species, seasonal activity patterns in insects or vertebrates, or resource pulses in aquatic and terrestrial systems (Both et al. 2006, Thackeray et al. 2016, Carter et al. 2018). In these contexts, temporal overlap may structure competition, facilitation, or trophic interactions in ways that are not captured by static or abundance-based approaches, especially in communities undergoing succession or restoration after disturbance. Similarly, *ecoTemporalNet* could be applied to host–parasite systems, where synchrony between host availability and parasite life stages determines transmission dynamics (Altizer et al. 2006).

Looking forward, several extensions of the framework are possible. First, incorporating sliding temporal windows or continuous-time representations could allow for finer-scale analysis of within-season dynamics, capturing the assembly and disassembly of communities in real time. Second, linking temporal networks across trophic levels, for example, explicitly coupling plant and pollinator phenologies would enable the study of cross-network synchronization and mismatch. Finally, integrating *ecoTemporalNet* outputs with null and predictive models could help identify underlying mechanisms (Yin and Rudolf 2024) and support forecasting of phenological network structure under future climate scenarios. Together, these directions highlight the potential of *ecoTemporalNet* to serve as a general framework for understanding how temporal structure shapes ecological systems across taxa, scales, and environmental gradients.

### Limitations

*ecoTemporalNet* uses phenological co-occurrence rather than what was observed ecologically. A caveat here, network metrics are sensitive to species richness, phenophases duration, and if weighted or not, which should be considered when comparing communities. Edges are directed and inherently imply onset ordering with ties resolved by end date; they do not imply causal influence. Path based measures (e.g. betweenness) describe connections between species rather than elapsed time movement.

### Conclusion

Temporal networks offer important insight into the structure and resilience of ecological communities by capturing directional timing, temporal overlap, and sequential dependency, features that are increasingly important for understanding ecological change under climate warming. In this article, we introduced *ecoTemporalNet* as a framework to quantify and interpret this temporal architecture and demonstrated its utility across two contrasting ecological systems. *ecoTemporalNet* provides ecologists with a powerful toolkit for quantifying phenological structure, identifying vulnerable or keystone temporal roles, and detecting reorganization in community timing. The example dataset analyzed with *ecoTemporalNet* illustrate how this approach can be used to explore flowering dynamics across years. By operationalizing it using *ecoTemporalNet*, we offer a replicable workflow for analyzing phenology using field-based temporal data, thereby providing valuable insights into temporal ecological resilience under climate change. Also, this approach can be extended to compare functional groups, years, or habitats. Future developments and applications of *ecoTemporalNet* will continue to expand its scope, improve interoperability with other ecological packages, and support robust, reproducible assessments of temporal dynamics in ecological communities across diverse systems.

## Author contributions

A.J., V.H.W.R. and J.H.R.L. conceived the package. A.J. developed the package with assistance from V.H.W.R. and J.H.R.L. A.J. wrote the first draft of the manuscript. All the authors contributed to reviewing and editing the manuscript.

## Acknowledgement

We would like to thank ETH Zurich for support during development of the package and the manuscript.

## Data availability statement

The *ecoTemporalNet* package is publicly available at: https://github.com/ajijohn/ecoTemporalNet. The data used in the examples are available from the original sources cited within the package documentation.

## References

Altizer, S., A. Dobson, P. Hosseini, P. Hudson, M. Pascual, and P. Rohani. 2006. Seasonality and the dynamics of infectious diseases. Ecology Letters 9:467–484.

Austin, M. W., A. B. Smith, K. M. Olsen, P. C. Hoch, K. N. Krakos, S. P. Schmocker, and N. E. Miller-Struttmann. 2024. Climate change increases flowering duration, driving phenological reassembly and elevated co-flowering richness. New Phytologist 243:2486–2500.

Bartomeus, I., J. S. Ascher, D. Wagner, B. N. Danforth, S. Colla, S. Kornbluth, and R. Winfree. 2011. Climate-associated phenological advances in bee pollinators and bee-pollinated plants. Proceedings of the National Academy of Sciences 108:20645–20649. Bascompte, J. 2009. Disentangling the Web of Life. Science 325:416–419.

Both, C., S. Bouwhuis, C. M. Lessells, and M. E. Visser. 2006. Climate change and population declines in a long-distance migratory bird. Nature 441:81–83.

Buckley, H. L., N. J. Day, G. Lear, and B. S. Case. 2021. Changes in the analysis of temporal community dynamics data: a 29-year literature review. PeerJ 9:e11250.

Burkle, L. A., J. C. Marlin, and T. M. Knight. 2013. Plant-Pollinator Interactions over 120 Years: Loss of Species, Co-Occurrence, and Function. Science 339:1611–1615.

Cannone, N., and S. Pignatti. 2014. Ecological responses of plant species and communities to climate warming: upward shift or range filling processes? Climatic Change 123:201–214.

CaraDonna, P. J., A. M. Iler, and D. W. Inouye. 2014. Shifts in flowering phenology reshape a subalpine plant community. Proceedings of the National Academy of Sciences 111:4916–4921.

Carter, S. K., D. Saenz, and V. H. W. Rudolf. 2018. Shifts in phenological distributions reshape interaction potential in natural communities. Ecology Letters 21:1143–1151.

Chase, J. M. 2003. Community assembly: when should history matter? Oecologia 136:489–498.

Elzinga, J. A., A. Atlan, A. Biere, L. Gigord, A. E. Weis, and G. Bernasconi. 2007. Time after time: flowering phenology and biotic interactions. Trends in ecology & evolution 22:432–439.

Fadrique, B., S. Báez, Á. Duque, A. Malizia, C. Blundo, J. Carilla, O. Osinaga-Acosta, L. Malizia, M. Silman, W. Farfán-Ríos, Y. Malhi, K. R. Young, F. Cuesta C., J. Homeier, M. Peralvo, E. Pinto, O. Jadan, N. Aguirre, Z. Aguirre, and K. J. Feeley. 2018. Widespread but heterogeneous responses of Andean forests to climate change. Nature 564:207–212.

Farzan, S., and L. H. Yang. 2018. Experimental shifts in phenology affect fitness, foraging, and parasitism in a native solitary bee. Ecology 99:2187–2195.

Forrest, J., and A. J. Miller-Rushing. 2010. Toward a synthetic understanding of the role of phenology in ecology and evolution. Philosophical Transactions of the Royal Society B: Biological Sciences 365:3101–3112.

Forrest, J. R. K. 2015. Plant-pollinator interactions and phenological change: what can we learn about climate impacts from experiments and observations? Oikos 124:4–13.

Harpole, W. S., L. L. Sullivan, E. M. Lind, J. Firn, P. B. Adler, E. T. Borer, J. Chase, P. A. Fay, Y. Hautier, H. Hillebrand, A. S. MacDougall, E. W. Seabloom, J. D. Bakker, M. W. Cadotte, E. J. Chaneton, C. Chu, N. Hagenah, K. Kirkman, K. J. La Pierre, J. L. Moore, J. W. Morgan, S. M. Prober, A. C. Risch, M. Schuetz, and C. J. Stevens. 2017. Out of the shadows: multiple nutrient limitations drive relationships among biomass, light and plant diversity. Functional Ecology 31:1839–1846.

Hautier, Y., P. A. Niklaus, and A. Hector. 2009. Competition for Light Causes Plant Biodiversity Loss After Eutrophication. Science 324:636–638.

HilleRisLambers, J., P. B. Adler, W. S. Harpole, J. M. Levine, and M. M. Mayfield. 2012. Rethinking Community Assembly through the Lens of Coexistence Theory. Annual Review of Ecology, Evolution, and Systematics 43:227–248.

Inouye, D. W. 2008. Effects of climate change on phenology, frost damage, and floral abundance of montane wildflowers. Ecology 89:353–362.

Kim, E.-K., and H.-H. Jo. 2016. Measuring burstiness for finite event sequences. Physical Review E 94:032311.

Körner, C. 2023. Concepts in Alpine Plant Ecology. Plants 12:2666.

Kudo, G., T. Imoto, T. Nagase, and H. X. Liew. 2025. Phenological mismatch between alpine flowers and bumble bees: its mechanism and impacts on the population dynamics of bumble bees. Oecologia 207:150.

Ogilvie, J. E., S. R. Griffin, Z. J. Gezon, B. D. Inouye, N. Underwood, D. W. Inouye, and R. E. Irwin. 2017. Interannual bumble bee abundance is driven by indirect climate effects on floral resource phenology. Ecology Letters 20:1507–1515.

Parmesan, C., and M. E. Hanley. 2015. Plants and climate change: complexities and surprises. Annals of Botany 116:849–864.

Rafferty, N. E., J. M. Diez, and C. D. Bertelsen. 2020. Changing climate drives divergent and nonlinear shifts in flowering phenology across elevations. Current Biology 30:432–441.

Rudolf, V. H. W. 2019. The role of seasonal timing and phenological shifts for species coexistence. Ecology Letters 22:1324–1338.

Scheffer, M., J. Bascompte, W. A. Brock, V. Brovkin, S. R. Carpenter, V. Dakos, H. Held, E. H. Van Nes, M. Rietkerk, and G. Sugihara. 2009. Early-warning signals for critical transitions. Nature 461:53–59.

Sponsler, D. B., F. Requier, K. Kallnik, A. Classen, F. Maihoff, J. Sieger, and I. Steffan-Dewenter. 2022. Contrasting patterns of richness, abundance, and turnover in mountain bumble bees and their floral hosts. Ecology 103:e3712.

Stemkovski, M., W. D. Pearse, S. R. Griffin, G. L. Pardee, J. Gibbs, T. Griswold, J. L. Neff, R. Oram, M. G. Rightmyer, C. S. Sheffield, K. Wright, B. D. Inouye, D. W. Inouye, and R. E. Irwin. 2020. Bee phenology is predicted by climatic variation and functional traits. Ecology Letters 23:1589–1598.

Thackeray, S. J., P. A. Henrys, D. Hemming, J. R. Bell, M. S. Botham, S. Burthe, P. Helaouet, D. G. Johns, I. D. Jones, D. I. Leech, E. B. Mackay, D. Massimino, S. Atkinson, P. J. Bacon, T. M. Brereton, L. Carvalho, T. H. Clutton-Brock, C. Duck, M. Edwards, J. M. Elliott, S. J. G. Hall, R. Harrington, J. W. Pearce-Higgins, T. T. Høye, L. E. B. Kruuk, J. M. Pemberton, T. H. Sparks, P. M. Thompson, I. White, I. J. Winfield, and S. Wanless. 2016. Phenological sensitivity to climate across taxa and trophic levels. Nature 535:241–245.

Theobald, E. J., I. Breckheimer, and J. HilleRisLambers. 2017. Climate drives phenological reassembly of a mountain wildflower meadow community. Ecology 98:2799–2812.

Vellend, M. 2010. Conceptual Synthesis in Community Ecology. The Quarterly Review of Biology 85:183–206.

Wolkovich, E. M., B. I. Cook, J. M. Allen, T. M. Crimmins, J. L. Betancourt, S. E. Travers, S. Pau, J. Regetz, T. J. Davies, N. J. B. Kraft, T. R. Ault, K. Bolmgren, S. J. Mazer, G. J. McCabe, B. J. McGill, C. Parmesan, N. Salamin, M. D. Schwartz, and E. E. Cleland. 2012. Warming experiments underpredict plant phenological responses to climate change. Nature 485:494–497.

Yin, H., and V. H. W. Rudolf. 2024. Time is of the essence: A general framework for uncovering temporal structures of communities. Ecology Letters 27:e14481.

